# *Agathobacter rectalis* consumes H_2_S produced by *Fusobacterium nucleatum*, alleviating its harmful effects on intestinal inflammation

**DOI:** 10.64898/2026.12.28.777146

**Authors:** Yuhang Hu, Cyril Anjou, Loic Brot, Rodrigo de Oliveira Formiga, Virginie Puchois Pisano, Perle Guarino Vignon, Qing Li, Harry Sokol, Nathalie Rolhion

**Affiliations:** Sorbonne Université, Inserm, Centre de Recherche Saint-Antoine, CRSA, F-75012 Paris, France; Gut, Liver & Microbiome Research (GLIMMER) FHU, F-75012, Paris, France; Micalis Institute, Université Paris-Saclay, Institut National de Recherche pour l’Agriculture, l’Alimentation et l’Environnement (INRAE), AgroParisTech, F-78350 Jouy-en-Josas, France; Gastroenterology department, Saint Antoine Hospital, APHP, F-75012 Paris, France

**Keywords:** Microbial interactions, *Agathobacter rectalis*, *Fusobacterium nucleatum*, H_2_S, inflammatory bowel disease

## Abstract

The gut microbiota of patients with inflammatory bowel disease (IBD) is characterized by an increase in pro-inflammatory bacteria and a decrease in anti-inflammatory bacteria. However, the interactions between microbes and their role in IBD remain poorly understood. By screening the effect of supernatants of IBD-enriched bacteria on the growth of IBD-depleted bacteria, we highlighted a commensalism (+/0) between *Agathobacter rectalis* and *Fusobacterium nucleatum*. *A. rectalis* growth was enhanced by hydrogen sulfide (H_2_S) generated from L-cysteine metabolism of *F. nucleatum*. *A. rectalis* decreased H_2_S levels in the supernatant of *F. nucleatum* and of *in vitro* cultures of human gut microbiota. *A. rectalis* mitigated the inhibition of mitochondrial respiration induced by *F. nucleatum* in intestinal epithelial cells as well as its harmful effects on intestinal inflammation in a murine DSS-induced colitis model. Our work uncovers a critical role of H_2_S in the cross-feeding between IBD-associated microbes, which consequently impacts the host. Strategies targeting microbial interactions might be considered in the future design of treatments for IBD.

## Introduction

Inflammatory bowel disease (IBD), encompassing Crohn’s disease (CD) and ulcerative colitis (UC), is characterized by chronic and relapsing inflammation of the gastrointestinal tract, and its incidence continues to rise worldwide.^1^ The exact pathogenesis of IBD remains unclear, primarily due to its multifactorial etiology. Although the interplay of host genetics, immune responses, environmental factors, and diet is well established,^2,3^ the gut microbiota has emerged as a pivotal contributor to both disease onset and progression.^4^ Indeed, IBD is associated with a bacterial and fungal dysbiosis, characterized by an overall loss of diversity, an increase in Proteobacteria (such as Adherent-Invasive *Escherichia coli* (AIEC),^5,6^ a potentially harmful bacterium), a decrease in Firmicutes (such as *Faecalibacterium prausnitzii*, an anti-inflammatory commensal bacterium^7^), a decreased proportion of *Saccharomyces cerevisiae* and an increased proportion of *Candida albicans*^8,9^ compared with healthy subjects. Interestingly, although *in silico* co-abundance analysis of microbiome data of hundreds of patients and healthy individuals indicates that the presence of certain microorganisms correlates with the presence or absence of others,^10–13^ much less is known about the biology underlying microbe-microbe interactions in the gut and their role in IBD.

As in other natural ecological systems, microbes in the human gut engage in both cooperative and competitive interactions that shape a balanced community essential for host health.^14–18^ Indeed, extensive cooperative interactions among different microbes optimize resource utilization and enhance their fitness. Competitive interactions, aimed at suppressing competitors for nutrients and space, can be mediated by limited or altered nutrient availability, type VI or type VII secretion system effectors, or bacteriocins.^18,19^ Some studies suggest microbial competition tends to dominate microbial ecosystems, whereas positive interactions appear less frequent.^20,21^ Imbalance in gut microbial interaction is increasingly recognized as a hallmark of disease.^22^ Recent multi-omics metabolic modeling in IBD microbiome highlighted a global depletion of cross-feeding interactions for various metabolites and altered metabolic exchanges between microbiome and host during inflammation.^23^ Microbial metabolites are key mediators of microbiome–host interactions.^24–26^ However, most studies have focused on the effects of individual metabolites in isolation, overlooking the complex metabolic interactions that occur within microbial communities. Addressing this complexity is therefore essential to better decipher mechanisms by which metabolites mediate microbial interactions and the resulting consequences in health and disease.

To investigate how molecules from one bacterium interfere with another bacterium, we screened the effects of supernatants (containing metabolites, bacteriocins, secretion system effectors) from bacteria enriched in IBD on the growth of bacteria depleted in IBD in pairwise combination. Bacteria enriched in IBD such as *Escherichia coli*,^6,27^ *Fusobacterium nucleatum*,^28^ *Ruminococcus gnavus*,^29^ *Veillonella parvula*,^30^ *Enterococcus faecium*^31^ and *Proteus mirabilis*,^32^ and bacteria depleted in IBD, such as *Faecalibacterium*,^7^ *Roseburia intestinalis*,^33^ *Agathobacter rectalis*,^34^ *Bifidobacterium longum*,^35^ *Bifidobacterium adolescentis*,^36^ *Blautia hansenii*,^37^ *Christensenella minuta*,^38^ *Subdoligranulum variabile*^39^ and *Akkermansia muciniphila*,^40^ were selected for interaction screening. We observed that the growth of *A. rectalis* was enhanced by the supernatant of *F. nucleatum*. Further investigation showed that H_2_S, a byproduct of L-cysteine metabolism by *F. nucleatum*, is the critical molecule responsible for the positive impact of the supernatant on the growth of *A. rectalis.* Supernatant from the coculture of *A. rectalis* with *F. nucleatum* counteracted the inhibition of mitochondrial respiration caused by *F. nucleatum* supernatant in intestinal epithelial cells. In addition, compared to *F. nucleatum* supernatant alone, supernatant of *F. nucleatum* cocultured with *A. rectalis* lessened weight loss and disease activity in a murine DSS-induced colitis model. Together, our findings uncover a critical role of H_2_S in cross-feeding between microbes associated with IBD, thereby regulating host physiological functions.

## Materials and Methods

### Strains, media and culture conditions

A total of 16 bacteria of human origin that have been associated with IBD were collected in the laboratory, including Adherent-Invasive *E. coli* strain LF82,^5^ non-pathogenic *E. coli* strain MG1655 (ATCC 700926), *Fusobacterium nucleatum* (DSM 19508), *Ruminococcus gnavus* (ATCC 29149), *Veillonella parvula* (DSM 2008), *Enterococcus faecium* (DSM 20477), *Proteus mirabilis* (DSM 4479), *Faecalibacterium duncaniae* (DSM 17677), *Roseburia intestinalis* (DSM 14610), *Agathobacter rectalis* (DSM 17629), *Bifidobacterium longum* (DSM 20219), *Bifidobacterium adolescentis* MH1-13 (gift from V. Robert), *Blautia hansenii* (DSM 20583), *Christensenella minuta* (DSM 22607), *Subdoligranulum variabile* (DSM 15176) and *Akkermansia muciniphila* (DSM 22959).

The bacterial culture was performed at 37℃ in an anaerobic chamber (COY, USA) filled with a mixture of gas (90% N_2_, 5% H_2_ and 5% CO_2_). All the above strains were precultured for at least 2 days in chamber before the experiment after recovery from -80℃ stock. YBHIc, composed of 37.5 g/L BHI (Brain Heart Infusion) broth (#53286, Sigma), 5 g/L yeast extract (#70161, Sigma) complemented with 2.2 μM vitamin k1 (#V3501, Sigma), 18.6 μM vitamin k3 (#M5625, Sigma), 10 μM hemin (#H9039, Sigma), 2.9 mM cellobiose (#C7252, Sigma), 2.8 mM maltose (#M5885, Sigma) and 2.8 mM L-cysteine hydrochloride monohydrate (#C6852, Sigma), was used as a uniform medium. To prepare nutrient-depleted medium, BHI broth was kept in the medium while complements and yeast extract were removed. To further exclude BHI components from medium, a defined medium mimicking BHI without infusions from calf brain and beef heart (called “BHI-infusion”) was prepared with 10 g/L peptone (#82450, Sigma), 17.6 mM Na_2_HPO_4_ (#S3264, Sigma), 11.1 mM glucose (#G-7021, Sigma) and 85.6 mM NaCl (#S9888, Sigma). Glucose or peptone was subsequently eliminated from this defined medium. To supplement H_2_S in medium, NaHS (#161527, Sigma) was used as H_2_S donor. Briefly, a fresh H_2_S stock solution (100 mM) was prepared immediately before use and added directly to YBHIc medium at the time of bacterial inoculation, without pH adjustment (medium pH: 6.6-6.7). Additions were performed at room temperature inside the anaerobic chamber, and cultures were then immediately sealed in Hungate tubes (#2047-16125, Bellco) and incubated at 37 °C. Culture sampling was performed with the syringe to avoid the evaporation of H_2_S.

To evaluate the effect of L-cysteine and L-methionine supplementation on *A. rectalis* growth, varying concentrations of these amino acids were added in YBHIc without initial L-cysteine supplementation.

A chemically defined medium (CDM) was prepared as described previously.^41^ This medium was composed of 0.1% glucose (#G-7021, Sigma), 58 mM K_2_HPO_4_ (#795496, Sigma), 15 mM KH_2_PO_4_ (#P0662, Sigma), 10 mM (NH_4_)_2_SO_4_ (#A2939, Sigma), 35 mM NaCl, 0.1 mM MnCl_2_·4H_2_O (#203734, Sigma), 2 mM MgSO_4_·7H_2_O (#63138, Sigma), 40 mM nicotinic acid (#72309, Sigma), 0.1 mM pyridoxine-HCl (#P9755, Sigma), 10 mM pantothenic acid (#21210, Sigma), 1 mM riboflavin (#PHR1054, Sigma), 0.3 mM thiamine-HCl (#T4625, Sigma) and 0.05 mM D-biotin (#B4501, Sigma). Peptone (#82450, Sigma), tryptone (#211705, BD), casitone (#225930, BD) and soytone (#243620, BD) were individually added into CDM at a concentration of 10 g/L. Individual amino acid (AA) supplied by Sigma was used to prepare AA mono-depleted medium (CDM with all AA except the one of interest) and AA mono-added medium (CDM with only the AA of interest added). Concentration of each AA was listed in **Table 1**.

**Table 1.** Concentrations of AAs used in CDM.

| **AAs** | **Concentration (mg/L)** | **Ref Sigma** |
|---|---|---|
| L-arginine | 200 | A5131 |
| L-histidine | 15 | H8125 |
| L-lysine·HCl | 40 | L-1262 |
| L-aspartic acid | 20 | A9256 |
| L-glutamic acid | 20 | G1251 |
| Glutamine | 54.057 | G7029 |
| L-serine | 30 | S4500 |
| L-threonine | 20 | T8625 |
| L-asparagine·H<sub>2</sub>O | 56.8 | A0884 |
| L-cysteine·HCl·H<sub>2</sub>O | 50 | 1.02839.0025 |
| L-proline | 20 | P4655 |
| alanine | 32.967 | A7627 |
| L-valine | 20 | V0500 |
| L-leucine | 50 | L1512 |
| L-isoleucine | 50 | I7383 |
| L-methionine | 15 | M9625 |
| L-phenylalanine | 15 | P5030 |
| L-tyrosine | 23.2 | T3754 |
| L-tryptophan | 5 | T0254 |
| Glycine | 10 | G7126 |
| Hydroxyl-L-proline | 20 | 56250 |

A system of three bottles of 100 mL connected by pipes was set up to enable gas exchange between bacterial cultures grown in different bottles. 30 mL of YBHIc were added to the bottles at either end (while the middle one remained empty unless stated) and bacteria were inoculated at a ratio of 1:100. Sampling for *A. rectalis* OD measurement was realized using a syringe installed on the lid of the bottle and connected to a pipe plunging directly into the culture of bacteria. Another syringe was placed on the lid of the bottle containing *F. nucleatum* and the pipe was maintained above the bacterial culture, which served for homogenizing the air shared in the connected bottles via pumping. 1 g Bismuth salicylates (#480789, Sigma) was added in the middle bottle to absorb the H_2_S and 0.45 μm filters (#514-0063, VWR) were installed at the end of pipes to avoid the entrance of powder in other bottles during sampling.

### Bacterial quantification

The optical density (OD) at 600 nm of the bacterial culture was measured either at the end point using a DEN-600 photometer (Biosan, Latvia) by sampling 1 mL of bacterial culture or continuously using the Stratus kinetic microplate reader (Cerillo, USA). Bacterial concentration in culture was measured using the bacterial cell counter Bactobox (SBT, Denmark) according to the protocol of the supplier. Briefly, 5 mL of bacterial culture were collected and mixed for 1 min with 5 mm glass beads (#1040170500, Sigma). The sample was then diluted 1/1000 in 10mL 10% PBS solution and the concentration of intact bacteria was determined using Bactobox.

qPCR was used to quantify bacteria in coculture experiments. DNA from the pellet of 1mL bacterial culture was extracted using the Godon protocol.^42^ 5 µL of DNA sample was mixed with 12.5 µL of 1× SYBR Green Universal Master MIX (#4364346, Thermo Fisher Scientific) and 1.25 µL of 10 µM corresponding forward/ reverse primers **(Table 2)**. qPCR of each sample with a total volume 20 µL was realized on StepOne™ Real-Time PCR System (Applied Biosystems, USA). The cycles consisted of 95 °C for 15 min and 40 cycles of 95 °C for 15 s and 60 °C for 1 min, followed by a melting curve analysis step. Data were calculated using standard curves generated from 10-fold serial dilutions of DNA from bacterial monocultures run in parallel with the experiment. The number of bacteria was determined using Bactobox and a correlation between bacterial number and determined amount of DNA was established. Results were expressed as cells/mL.

**Table 2.**
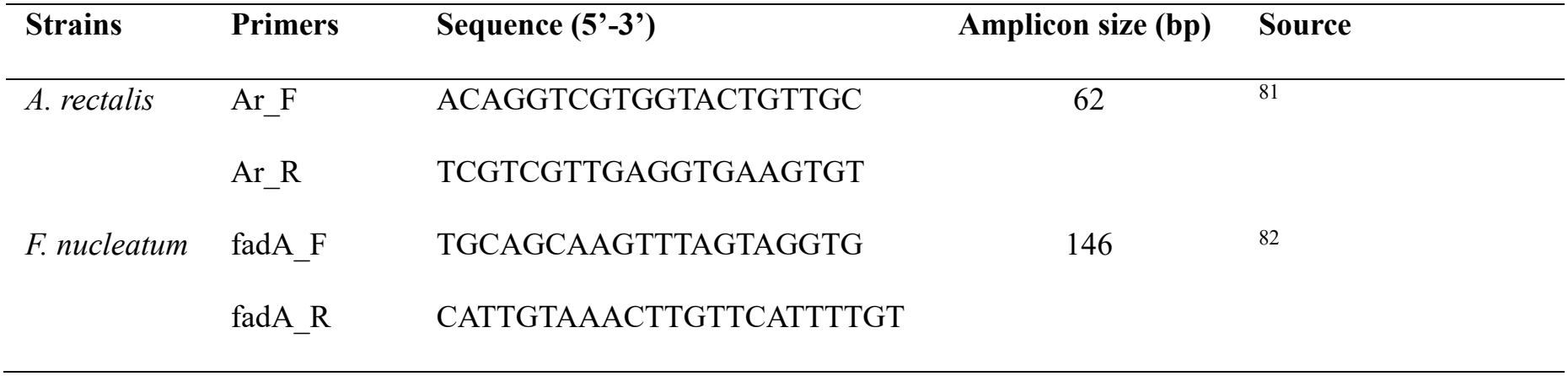
Primers used in qPCR quantification.

### Screening the effects of bacterial supernatants on bacterial growth

Bacterial growth in supernatant medium (SM) and in YBHIc was compared in order to study the effects of bacterial supernatants. Supernatants from the bacteria cultured for 24 h were collected by centrifugation at 4500 g for 15 mins and were filtered through 0.22 µM filter (#83.1826.001, SARSTEDT). To replenish the nutrients depleted during bacterial growth, YBHIc was added to supernatants to achieve a theoretical OD_600_ for each bacterial culture before centrifugation of 0.7. Subsequently, an equal volume of YBHIc was mixed with the adjusted supernatants to make SM. The bacterium was inoculated at a dilution of 1:100. After inoculation, 200 µL were loaded per well on 96-well plate (#10334791, Falcon™). Growth of bacteria in plate was monitored by measuring OD_600_ overtime in a Stratus plate reader. Bacterial growth was quantified by the area under curve (AUC) of the growth curve during 48 h. Effect of supernatants on the tested bacterium was assessed by comparing AUC in SM to that in YBHIc. AUC ratio was calculated with the following equation: AUC ratio = (AUC_SM_ – AUC_YBHIc_) / AUC_YBHIc._

### Bacterial coculture assays

Co-culture was implemented by inoculating two strains in medium YBHIc at the same time. Briefly, the two bacterial species were diluted individually to 1:100 in 10 mL YBHIc. After 15 h and 24 h of culture, 1 mL bacterial culture was collected and centrifuged at 11000 g for 10 min. Pellets were stored at -20 ℃ until DNA extraction.

Membrane-separated co-culture was implemented using Duet coculture platform (Cerillo, USA), in which paired wells were separated by a 0.22 µm membrane in a plate. The two bacterial strains were diluted separately to 1:100 in YBHIc, then 800 µL were loaded per well on the plate. OD_600_ of bacteria in each well was monitored by the real-time plate reader Stratus.

### Treatments of bacterial supernatants

Prior to heat treatment, the tubes of *F. nucleatum* supernatant, which had been prepared as described above, were sealed with parafilm to minimize the entrance of O_2_ during treatment. The sealed tubes were boiled at 95°C in a water bath for 15 minutes, then rapidly cooled on ice.

Several enzymes (proteinase K (#740506, Macherey-nagel), DNase I (#11284932001, Sigma), papain (#1495005, Sigma), pepsin (#10108057001, Sigma), pronase (#10165921001, Sigma), trypsin (#T0303, Sigma) and lysozyme (#L4919, Sigma)) were added to *F. nucleatum* supernatant to a final concentration of 500 μg/mL, except for proteinase k (50 μg/mL). After a 3 h incubation at 37℃, the samples were boiled as described above to inactivate the enzymes, then centrifuged at 4500 g for 10 mins and filtered through 0.22 μm filter.

To separate molecules contained in *F. nucleatum* supernatant based on their molecular weight, supernatant was loaded onto Amicon® Ultra centrifugal filter (molecular weight cut-offs 3k Daltons) and centrifuged at 4500 g for 50 min. After centrifugation, the volumes of two separated fractions were adjusted with YBHIc to the initial loaded volume.

For the lyophilization, 5 mL of bacterial supernatant and medium were frozen at -80 °C overnight. Frozen samples underwent drying at -55°C and 0.3 mbar in Lyovapor L-200 (Buchi, UK) for 48 hours. The dried samples were reconstituted in equal volumes of sterile Milli-Q water, filtered through 0.22 µm filter and used immediately.

In parallel with the *F. nucleatum* supernatants, all of the above treatments were also performed on the YBHIc control to ensure the observed effect was not due to effects on the constituents of the medium. Treated supernatants or treated YBHIc were then mixed 1:1 with YBHIc and *A. rectalis* was inoculated at dilution 1:100. OD_600_ of *A. rectalis* was measured after 15 h of culture.

### Metabolites quantification

H_2_S concentration was measured using methylene blue assay.^43,44^ This assay detects total dissolved sulfide (H₂S, HS⁻ and S²⁻) in the bacterial supernatants. Of note, the initial pH of YBHIc was 6.6 - 6.7. After 24 h of incubation, the pH of *F. nucleatum* cultures remained stable (6.69 ± 0.09), whereas that of *A. rectalis* cultures decreased to 5.62 ± 0.24. Given a pKa₁ of H₂S of ∼7.0, undissociated H₂S represents a major fraction of total sulfide at these pH values. Briefly, 100 μL bacterial supernatant was mixed equally with 0.85 % zinc acetate (#1088020250, Sigma) solution containing 3 % NaOH (#221465, Sigma). 35 μL solution containing 0.4 % N,N-Dimethyl-p-phenylenediamine sulfate (#186384, Sigma), 0.6 % Ferric chloride (#157740, Sigma) and 6 M HCl were then added to form methylene blue. Absorbance at 670 nm was subsequently measured. NaHS was used as a standard to determine the concentration of H_2_S in the solution. % of H_2_S residue at each time was expressed as Abs670nm/ Abs670nm[0h].

NH_3_ concentration was measured with the ammonia assay kit (#K-AMIAR, Megazyme). Fresh supernatants of *F. nucleatum* were collected and the quantification was done according to the protocol provided by supplier.

Pyruvate concentration was measured with the kit pyruvate-Glo™ Assay (#j4051, Promega). *F. nucleatum* supernatants were collected and stocked at -20℃. The quantification was performed according to the protocol from supplier.

### Stool culture in MiPro model

Stool samples were collected from healthy volunteers aged 25 to 60. All human samples were collected with informed written consent. Exclusion criteria included diagnosed diseases, antibiotic use in the last three months, probiotic or prebiotic use in the last month, and pregnancy. The stools from six healthy volunteers ((four men (mean age: 32.3 y ± 5, mean BMI: 24.06 kg/m^2^ ± 1.82) and two women (mean age: 51.5 y ± 5, mean BMI: 23.53 kg/m^2^ ± 0.6)) were stocked at -80°C as described previously.^45^ These samples were then thawed at 37°C in anaerobic chamber, diluted to a final concentration of 2.5% (w/v) with MiPro medium^46^ and 0.96 mL was loaded per well in 96-deep-well plate (#732-0585, VWR). *A. rectalis*, which was cultured in YBHIc for 24 h before MiPro experiment, was diluted 1:2 by YBHIc and 0.24 mL were added in 96-deep-well plate. The samples without bacterial inoculation were used as controls and an equal volume of YBHIc were added. The plate was sealed with impermeable aluminum film (#6570, Corning™) and shaken at 600 rpm at 37°C in anaerobic chamber for 24 h. 120 µL of culture were then collected and centrifuged at 4000 g for 10 min to pellet micro-organisms. H_2_S concentrations in the harvested supernatants were measured as described above.

### Cell line culture

Non-tumorigenic intestinal epithelial cells NCM460 (#305430, Cytion) were grown in DMEM, high glucose (#10741574, Gibco) supplemented with 10 % heat-inactivated fetal bovine serum (#10437028, Gibco), 1 mM sodium pyruvate (#11360070, Gibco) and 1 % non-essential amino acids (#12084947, Gibco). Cells were cultured at 37°C in a humidified atmosphere containing 5 % CO_2_.

### Seahorse metabolic flux analysis

XF96 cell culture microplate was precoated with poly-L-lysine (#A3890401, Gibco) to immobilize the cells. NCM460 cells were seeded at a concentration of 20,000 cells per well in the precoated microplate with the growing medium as described above. Cells were incubated at 37°C overnight in the humidified atmosphere containing 5 % CO_2_. XF Cell Mito Stress Test was performed according to the protocol of manufacturer. Briefly, cells were washed 2 times with Seahorse assay medium, which is composed of XF DMEM medium, pH 7.4, XF 10 mM glucose, XF 1 mM pyruvate and XF 2 mM glutamine. After washing, cells were incubated at 37°C without CO_2_ for 1 h. In parallel, bacterial supernatants from *A. rectalis* and *F. nucleatum* (monocultures or co-culture in YBHIc) were collected after 24 h of culture, as described above, and added to the cells at a final concentration of 10 % (v/v, corresponding to ∼0.1 mM H₂S for *F. nucleatum* supernatant). Stock solutions (100 mM) of NaHS or sodium butyrate (#303410, Sigma) were freshly prepared in Seahorse assay medium, filtered before use and subsequently added to the cells to the final concentrations shown in figure legends. For H₂S re-supplementation, a freshly prepared NaHS stock solution was diluted in the bacterial co-culture supernatant to the concentrations indicated in the figure legends. Immediately after re-supplementation, the supernatants were added to the cells at a final concentration of 10 % (v/v). Measurements were performed using a Seahorse XF96 Extracellular Flux Analyzer (Agilent Technologies). Oxygen consumption rate (OCR) was monitored by sequential injections of 1.5 μM oligomycin, 1 μM FCCP (Trifluoromethoxy carbonylcyanide phenylhydrazone) and 0.5 μM rotenone and antimycin A. After the measurement, LDH cytotoxicity was assessed following manufacturer’s recommendations (#11644793001, Roche). The number of cells was determined by Hoechst labeling (#62249, Invitrogen^TM^) in Cytation 5 microscope (Agilent BioTek). Final results of Mito stress assay were presented as pmol O_2_/min/1000 cells.

### Dextran Sodium Sulfate (DSS)-induced colitis in mice

6- to 8-week-old wild-type female C57BL/6 mice (body weight 17-22 g) from Charles Rivers Lab Services were housed in a pathogen-free animal facility from Saint-Antoine Research Center/Sorbonne University *Plateforme d’hébergement et d’expérimentation animale* (PHEA). Mice were maintained at 21°C under a 12-hour light-dark cycle with water and food *ad libitum*. Mice were acclimatized for 7 days prior to the experiment and housed in groups of six per cage, with cage allocation performed randomly. They were then administered daily for 12 days with 200 µl of supernatant of *F. nucleatum* alone or cocultured with *A. rectalis* by gavage. To prevent oxidation, bacterial supernatants were kept in Hungate tubes, stored at -20°C and prepared every 4 days over the 12 days experiment. In parallel, to induce colitis, mice were administered DSS (#160110, MP Biomedicals) at 2 % in drinking water *ad libitum* for 7 days and were then allowed to recover by drinking unsupplemented water for 5 days. Body weight, blood in the stool, and stool consistency were analyzed daily. Humane endpoints were defined as body weight loss exceeding 20 % and mice reaching this endpoint were euthanized immediately. The severity of colitis was assessed using body weight and the disease activity index (DAI) with the modified method of Cooper and colleagues.^47^ No adverse events were observed beyond those expected from DSS administration (weight loss, soft stools and rectal bleeding). At the end of the experiments, animals were euthanized by cervical dislocation, performed by trained and experienced experimenters.

To minimize confounding factors, gavage and daily monitoring were performed by the same investigators, following a fixed order. Investigators were not blinded to group allocation during daily scoring or data analysis. The experiment was performed in two independent replicates with 6 mice per group (12 mice per supernatant group, 24 mice in total). Group size was determined based on our laboratory’s previous experience with this model, no formal sample size calculation was performed. Data from the two experiments were pooled. Five mice (3 in the *F. nucleatum* supernatant group and 2 in the co-culture supernatant group) reached the humane endpoint before the end of the protocol and were excluded from the analysis, leaving 9 and 10 mice in the *F. nucleatum* and co-culture supernatant groups, respectively.

### *In silico* reconstruction of sulfur metabolism pathways

Putative sulfur metabolism pathways of *A. rectalis* DSM 17629 were reconstructed from the annotated genome (GCF_000209935.1). Reference pathways for cysteine/methionine biosynthesis were retrieved from the BioCyc database (version 30.0) and homologs were identified by BLASTp (version 2.17.0) against the reference proteome using characterized enzyme from *Bacillus subtilis* strain 168 (Proteome ID UP000001570) or *Clostridioides difficile* strain 630 (UP000001978). The resulting schematic pathway map was drawn in Biorender.

### Bioinformatics analysis of the Suivithèque IBD cohort

*F. nucleatum* and *A. rectalis* relative abundances were extracted from MetaPhlAn4^48^ species- and SGB-level taxonomic profiles calculated on the Suivitheque cohort^49^, which comprised individuals from the French population, including healthy donors (males = 32, females = 62, not available = 4) and patients diagnosed with IBD (males = 346, females = 410), with an age range of 14 to 86 years. The abundances were centered-log-ratio (CLR) transformed at both the species and SGB level. For each *F. nucleatum* species/SGB, association with *A. rectalis* CLR-abundance was tested using multivariable linear regression, adjusting for disease state (Healthy donor, Crohn’s disease/Ulcerative colitis, flare/remission), recent antibiotic use (<1 month), age, sex and BMI; p-values were corrected for multiple testing across taxa using the Benjamini-Hochberg (FDR) procedure. Samples were classified as *F. nucleatum*-positive when relative abundance exceeded 0.05 %, and differences in *A. rectalis* CLR-abundance between *F. nucleatum*-positive and -negative samples were assessed by Wilcoxon rank-sum tests (BH-adjusted), stratified by control/IBD status. To test whether the inverse association between *F. nucleatum* and *A. rectalis* presence held independently of disease activity, presence/absence data within the IBD cohort were further analyzed by a multivariable logistic regression (*A. rectalis* presence as outcome, *F. nucleatum* presence and disease state - CD flare/remission, UC flare/remission - as predictors).

Functional analysis of the metagenomic samples (pathway profiles and gene-family abundances) was performed using HUMAnN3 (version v3.9.0, ChocoPhlAn database v31 and UniRef90 database release 201901b (PMID: 33944776). Abundance of genes involved in sulfur (H₂S) metabolism was estimated by summing RPKM values of a curated gene family list (PMID: 39152482) across each sample’s functional profile; log2-transformed values were compared across disease states (HD, CD remission, CD flare, UC remission, UC flare) using Kruskal-Wallis tests followed by pairwise Wilcoxon rank-sum tests (BH-adjusted).

### Statistical analysis

Data were analyzed using R (version 4.3.2). Plots were generated using *ggpubr* and *ggplot2* package and data are expressed as the mean ± standard error of the mean. For assessing statistical significance among three or more groups, a one-way analysis of variance (ANOVA), Tukey’s honestly significant difference (HSD) test, Wilcoxon test and Dunnett’s test were utilized. The t-test was performed for the comparison between two groups. Non-parametric Wilcoxon test was used for the data analysis of *in vivo* experiment. Statistical significance between groups was indicated by asterisk in the figures, “⁎” indicates *p<*0.05, “⁎⁎” indicates *p<*0.01, “⁎⁎⁎” indicates *p<*0.001 and “⁎⁎⁎⁎” indicates *p<*0.0001. The n noted in each figure legend represents the number of biological replicates.

## Results

### *F. nucleatum* affects the growth of *A. rectalis* positively

To identify putative interactions between bacterial species associated with IBD, we screened the effects of supernatants from seven IBD-enriched species on the growth of nine IBD-depleted species using the Stratus kinetic microplate reader. Growth of IBD-depleted bacteria was affected heterogeneously by the supernatants of different IBD-enriched bacteria **(Fig. 1A)**. The growth of some bacteria, such as *F. duncaniae*, *R. intestinalis*, *B. adolescentis* and *S. variabile*, was unaffected by the supernatants from bacteria enriched in IBD. The growth of *B. hansenii* was inhibited by the supernatants of all IBD-enriched bacteria, except for *V. parvula*, while *A. muciniphila* growth was increased by most supernatants. Interestingly, *F. nucleatum* supernatant increased the growth of *A. rectalis*, whereas it tended to inhibit the growth of the other bacteria tested. This latter finding was confirmed in a large volume experiment **(Fig. 1B),** in which a higher abundance of *A. rectalis* was observed at 15 h in the presence of *F. nucleatum* supernatant compared to YBHIc medium, as measured by OD_600_, determination of intact cell concentrations and qPCR. To further analyze the interaction between *F. nucleatum* and *A. rectalis*, two different co-culture assays were performed between these two strains. Firstly, in a direct co-culture assay (**Fig. 1C**), we observed that the abundance of *A. rectalis* was higher when it was cocultured with *F. nucleatum* than in monoculture **(Fig. 1D)**, while *F. nucleatum* abundance remained statistically unchanged in the presence of *A. rectalis* **(Fig. 1E)**, suggesting a unidirectional interaction between the two bacteria. Secondly, in a membrane-separated co-culture assay, enabling the exchange of small molecules (such as metabolites) but no direct contact between two bacteria **(Fig. 1F)**, *A. rectalis* showed better growth in the presence of *F. nucleatum* than in monoculture **(Fig. 1G).** This result demonstrates that *F. nucleatum* has a positive impact on the growth of *A. rectalis* via small molecules secreted in its supernatant. There was no significant difference in the growth of *F. nucleatum* in monoculture or in coculture with *A. rectalis* **(Fig. 1H**), indicating a commensalism (+/0) between *A. rectalis* and *F. nucleatum*.

**Fig. 1.**
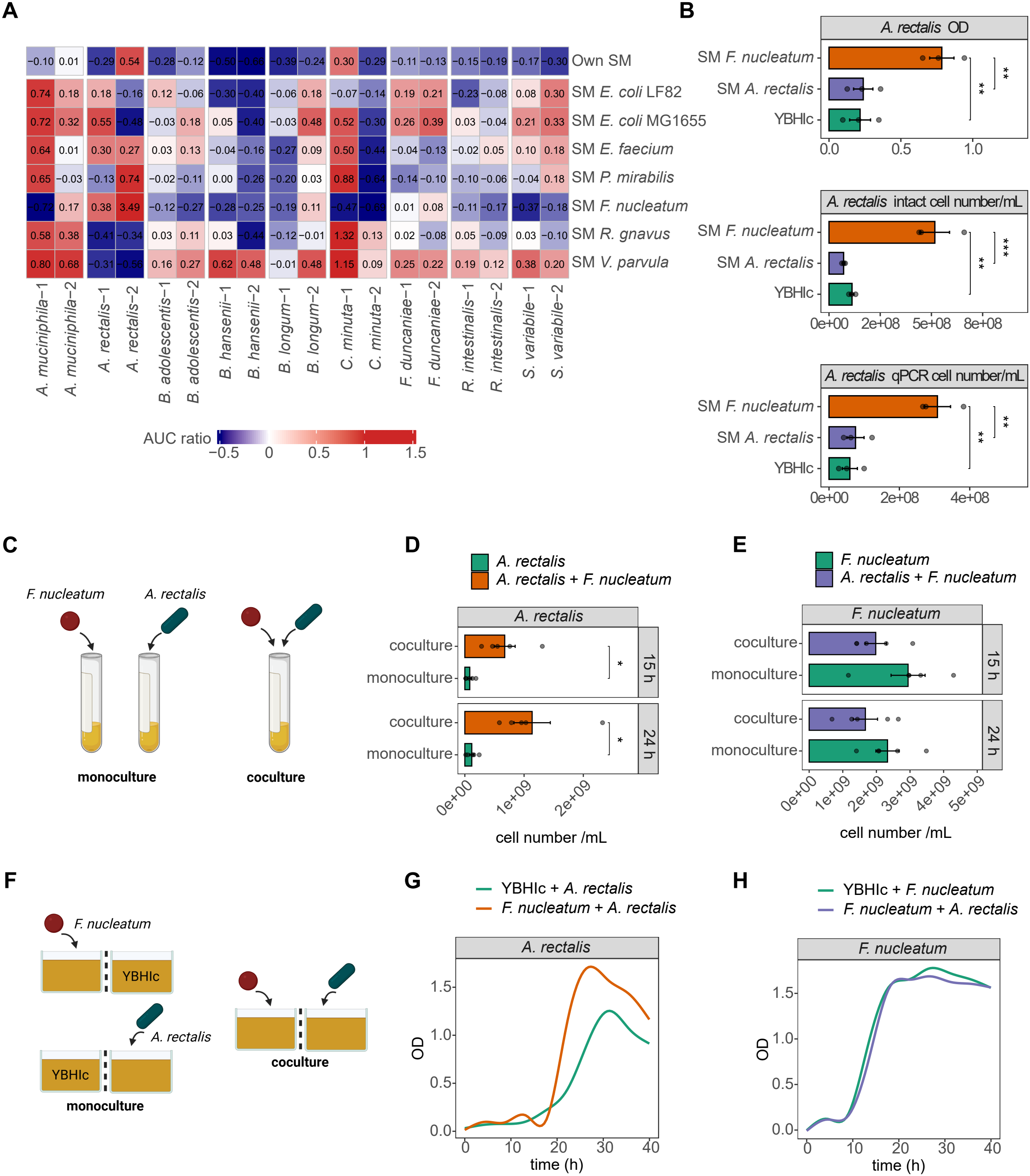
*F. nucleatum* positively affects growth of *A. rectalis*. **(A)** Areas under curve (AUC) ratios of IBD-depleted strains grown in presence of supernatant media from IBD-enriched strains. 1, 2 represent two independent experiments. AUC ratio = (AUC_SM_ – AUC_YBHIc_) / AUC_YBHIc_. **(B)** Abundance of *A. rectalis* in *F. nucleatum* supernatant medium, in its own supernatant medium and in YBHIc medium. Abundance was determined at 15 h by OD_600_, Bactobox and qPCR, n=3. **(C)** Diagram of the coculture assay. **(D, E)** Concentrations of *A. rectalis* and *F. nucleatum* in coculture assay determined by qPCR n=5. **(F)** Diagram of membrane-separated coculture assay. **(G, H)** Representative OD_600_ growth curves of *A. rectalis* and *F. nucleatum* in membrane-separated coculture of 3 independent experiments. Bars represent mean ± sem and individual point denotes biological replicate. Levels of significance were determined by one-way ANOVA, Tukey’s HSD (B) and t test (G, H). \**p* <= 0.05, \*\**p* <= 0.01, \*\*\**p* <= 0.001.

### Utilization of L-cysteine by *F. nucleatum* leads to enhanced growth of *A. rectalis*

To decipher the molecular mechanisms underlying the beneficial effects of *F. nucleatum* supernatant on the growth of *A. rectalis*, we analyzed the abundance of *A. rectalis* grown in the supernatants of *F. nucleatum* treated by heat, enzymes or separated into different molecular weight fractions. After heating or enzymatic digestion (by trypsin, pronase, pepsin, papain, proteinase K, DNase or lysozyme), the positive effect of *F. nucleatum* supernatant on the growth of *A. rectalis* was still observed **(Fig. 2A)**. In addition, < 3kDaltons fraction of *F. nucleatum* supernatant recapitulated the beneficial effect on the growth of *A. rectalis*, whereas the > 3kDaltons fraction had a lower effect **(Fig. 2A)**. Collectively, these findings suggest that the molecules responsible for the effect of *F. nucleatum* supernatant on *A. rectalis* growth are small heat-stable compounds (< 3kDaltons) that are unlikely to be proteins, DNA, or peptidoglycans. To understand the origin of these small molecules, we examined the effects of the supernatants of *F. nucleatum* grown in different nutrient-depleted media (**Fig. 2B**). An increase of *A. rectalis* OD_600_ was still observed after culture in the supernatant of *F. nucleatum* grown in BHI, which was depleted sequentially of yeast extract, complements (L-cysteine, Hemin, Maltose, Cellobiose, Vitamins K1 and K3), infusion and glucose. However, complete removal of protein sources (by removing infusions and peptone) from the *F. nucleatum* culture medium resulted in the loss of the beneficial effect of *F. nucleatum* supernatant on the growth of *A. rectalis*. To confirm the implication of a proteinaceous source, we supplemented proteinaceous substrates in the protein-free chemically defined medium (CDM) to grow *F. nucleatum.* Effects of *F. nucleatum* supernatant on *A. rectalis* growth were restored by the addition of peptone, tryptone, casitone and soytone in the growing medium for *F. nucleatum* **(Fig. 2C)**, suggesting that a proteinaceous source is essential for *F. nucleatum* to produce the molecules having a beneficial effect on *A. rectalis* growth. As proteases treatment did not affect the ability of *F. nucleatum* supernatant to promote the growth of *A. rectalis* (**Fig. 2A**), we hypothesized that a proteinaceous source might provide essential amino acids for bacterial metabolism. To identify which specific amino acid(s) (AA) contribute(s) to the effect of *F. nucleatum* supernatant on *A. rectalis* growth, 21 AAs were added individually into CDM **(Fig. 2D)**. Addition of L-cysteine alone recapitulated the positive effect of the supernatant of *F. nucleatum* grown in CDM in presence of all AAs. Meanwhile, the depletion of L-cysteine during the growth of *F. nucleatum* abolished specifically the effect of its supernatant on the growth of *A. rectalis*. All these results indicate that L-cysteine is the direct source used by *F. nucleatum* to produce the small molecules (< 3k Daltons) in its supernatant, promoting the growth of *A. rectalis*.

**Fig. 2.**
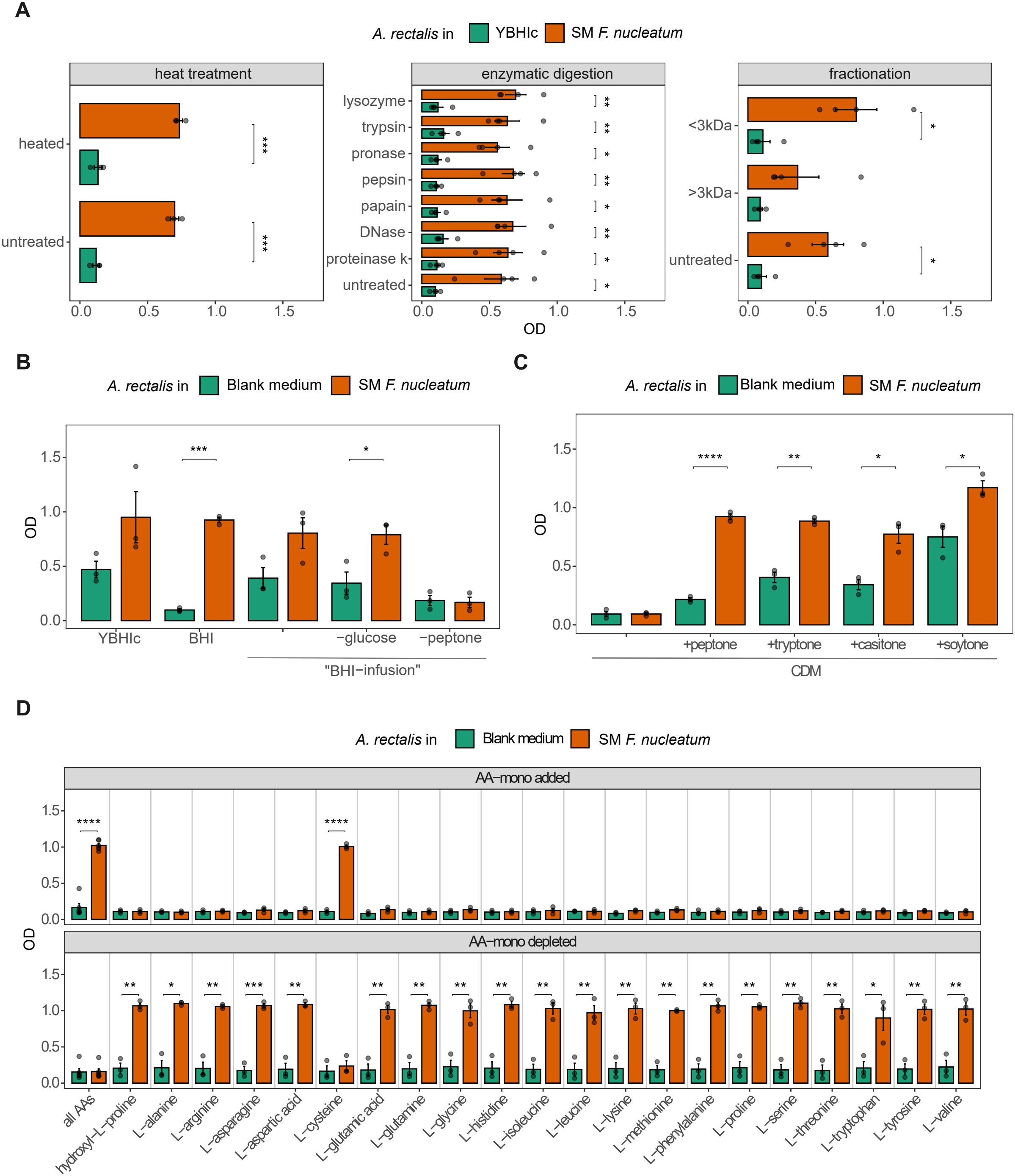
Utilization of L-cysteine by *F. nucleatum* leads to enhanced growth of *A. rectalis*. OD_600_ of *A. rectalis* at 15 h **(A)** in heat treated, enzyme digested and fractionated *F. nucleatum* supernatant, n=3-4; **(B)** in supernatants of *F. nucleatum* grown in nutrient -depleted media, n=3; **(C)** in supernatants of *F. nucleatum* grown in chemically defined medium (CDM) supplemented with different proteins sources, n=3; **(D)** in supernatants of *F. nucleatum* grown in amino acid (AA) mono-added and mono-depleted CDM, n=3. Bars represent mean ± sem and individual point denotes biological replicate. Data were analyzed by t test. \**p* <= 0.05, \*\**p* <= 0.01, \*\*\**p* <= 0.001, \*\*\*\**p* <= 0.0001.

### H_2_S is the key molecule in *F. nucleatum* supernatant responsible for the positive effect on the growth of *A. rectalis*

It is known that *F. nucleatum* produces pyruvate, NH_3_ and H_2_S from L-cysteine^50^. We measured the concentrations of these three metabolites in supernatants of *F. nucleatum* grown from YBHIc and CDM+L-cysteine **(Fig. 3A)**. Surprisingly, pyruvate was consumed by *F. nucleatum* in YBHIc and was nearly undetectable in CDM+L-cysteine. NH_3_ was enriched in the supernatant of *F. nucleatum* grown in YBHIc compared to the medium without inoculation after 24 h, but its level remained constant during the culture of *F. nucleatum* in CDM+L-cysteine. Concentration of H_2_S increased in the supernatants of *F. nucleatum* cultured in YBHIc and CDM+L-cysteine media. To determine the role of H_2_S in the growth of *A. rectalis*, we removed this gas molecule from the supernatant of *F. nucleatum* grown in CDM+L-cysteine by lyophilization **(Fig. 3B)** and then compared the growth of *A. rectalis* in the untreated and lyophilized media. H_2_S was significantly reduced from 0.198 ± 0.03 mM in untreated samples to 0.001 ± 0.001 mM in the reconstituted samples after lyophilization **(Fig. 3B)**. Interestingly, the beneficial effect of *F. nucleatum* supernatant on *A. rectalis* growth was lost after lyophilization **(Fig. 3C)**, suggesting that H_2_S is the essential molecule linked to the effect of the supernatant. To further confirm the role of H_2_S produced by *F. nucleatum* in promoting the growth of *A. rectalis*, we connected bottles containing cultures of each bacterium with pipes to enable gas exchange **(Fig. 3D)***. A. rectalis* showed higher OD_600_ when connected to *F. nucleatum*, as compared to the medium without *F. nucleatum* inoculation **(Fig. 3E)**. This beneficial effect on growth was then lost when a H_2_S absorber, bismuth salicylates, was included in our experimental system **(Fig. 3E)**. In addition, adding a H_2_S donor (NaHS) directly to the *A. rectalis* culture medium at concentrations ranging from 5 µM to 100 µM induced a dose-dependent beneficial effect on *A. rectalis* growth **(Fig. 3F)**. Of note, an inhibition of *A. rectalis* growth was observed when a higher concentration of NaHS (500 µM) was used, as previously reported.^51^ Taken together, all these data indicated that H_2_S produced by *F. nucleatum* through the metabolism of L-cysteine enhances the growth of *A. rectalis*.

**Fig. 3.**
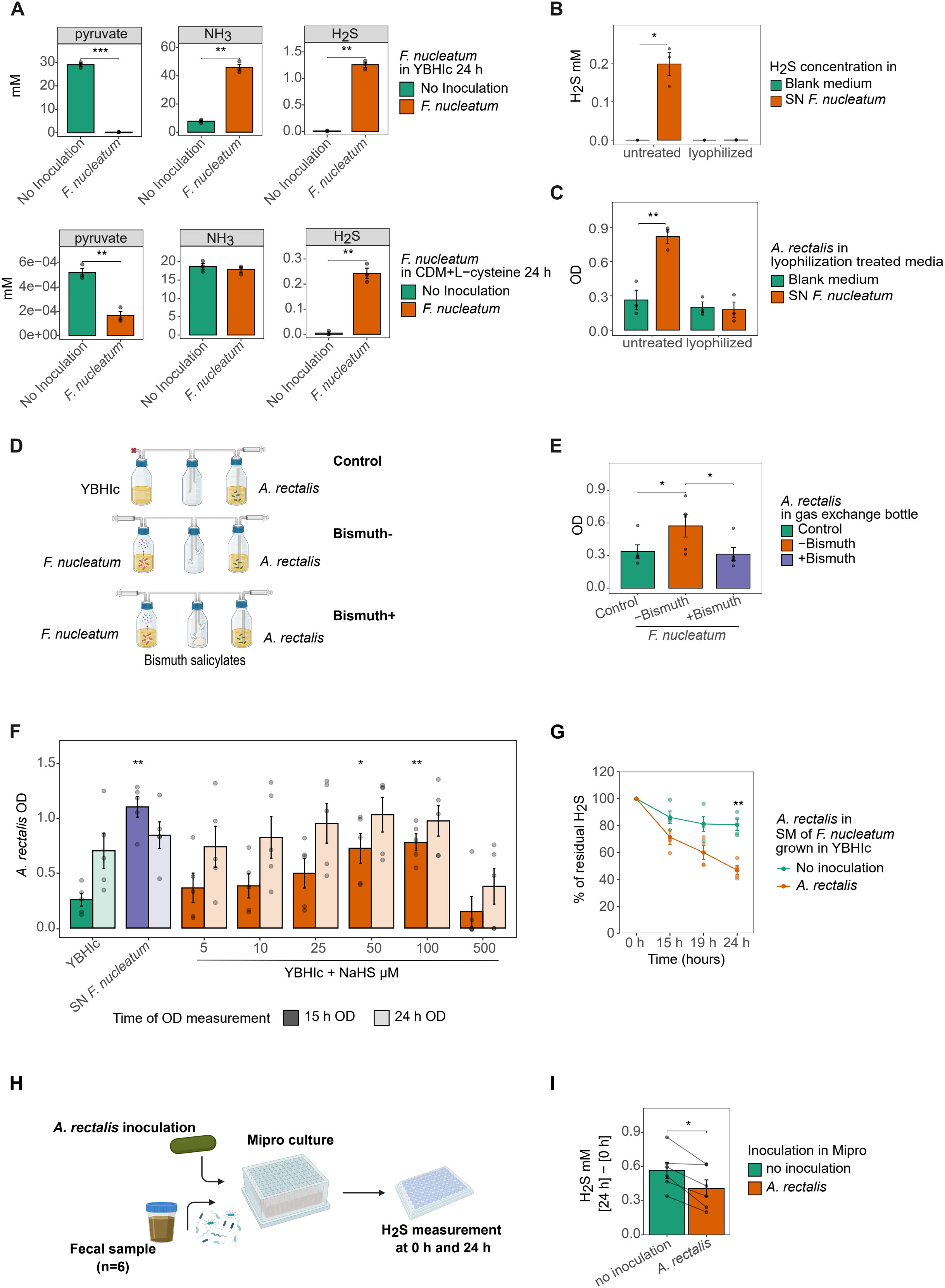
H_2_S is the key molecule responsible for the positive effect of *F. nucleatum* supernatant on *A. rectalis* growth. **(A)** Pyruvate, NH_3_ and H_2_S concentrations in *F. nucleatum* supernatants after 24 h of growth in YBHIc and CDM supplemented with L-cysteine, n=3. **(B)** H_2_S concentrations in blank medium or in lyophilized or untreated *F. nucleatum* supernatants grown in CDM+L-cysteine, n=3. **(C)** OD_600_ of *A. rectalis* grown for 15 h in blank medium or in lyophilized or untreated *F. nucleatum* supernatants grown in CDM+L-cysteine, n=3. **(D)** Diagram of gas exchange bottle system containing *A. rectalis, F. nucleatum* and bismuth salicylates. OD_600_ of *A. rectalis* grown **(E)** for 15 h in the gas exchange system, n=5; **(F)** for 15 h or 24 h in the medium supplemented with different amounts of NaHS, n=5. **(G)** % of residual H_2_S following the inoculation of *A. rectalis* in SMs of *F. nucleatum* grown in YBHIc, n=6. **(H)** H_2_S level measurement after human microbiota culture in MiPro model; **(I)** H_2_S level after 24h culture of human microbiota inoculated with *A. rectalis* in MiPro model. Each point represents one stool donor, n=6. Bars in the graphic represent mean ± sem and individual point denotes biological replicate. Data were analyzed using t test (in A, B, C, G), paired Wilcoxon test (I), Wilcoxon test (in E) and Dunnett’s test (in F, reference condition: YBHIc; comparison was done across media conditions grouped by time point). \**p* <= 0.05, \*\**p* <= 0.01, \*\*\**p* <= 0.001.

### *A. rectalis* consumes H_2_S

To assess if *A. rectalis* could consume H_2_S, concentrations of H_2_S were monitored overtime in the supernatant media of *F. nucleatum* grown in YBHIc and inoculated or not with *A. rectalis*. A spontaneous decrease of H_2_S concentration was observed in the SM of *F. nucleatum* without inoculation. However, presence of *A. rectalis* triggered a significant reduction of residual H_2_S in comparison to medium without inoculation after 24 h culture **(Fig. 3G)**, showing that *A. rectalis* consumes H_2_S. To investigate whether *A. rectalis* can utilize H_2_S produced by human gut microbiota, we conducted stool culture experiments in the MiPro system, a 96-deep well plate-based culturing model that can preserve the compositional and functional characteristics of individual human gut microbiome.^45,46^ We compared H_2_S levels in *in vitro* cultures of human gut microbiota with and without the addition of *A. rectalis* **(Fig. 3H)**. H₂S concentrations reached in the MiPro model after 24 h of culture (0.3-0.85 mM) fall within the range reported for the human intestine (0.3-3.4 mM),^52^ suggesting that the H₂S levels produced in MiPro correspond to physiological conditions. In comparison to the stool culture without inoculation, inoculation of *A. rectalis* significantly lowered the H_2_S concentration in MiPro after 24 h culture **(Fig. 3I)**, revealing that *A. rectalis* is able to consume H_2_S generated by the human gut microbiota.

To understand how H_2_S consumption enhances *A. rectalis* growth, we reconstructed *in silico* sulfur metabolism pathways in *A. rectalis* (**Fig. S1A**). Presence of *cysE, cysK*, *metY* and *metH* suggest that *A. rectalis* could use exogenous H_2_S for the synthesis of L-cysteine and L-methionine. To validate this hypothesis, we monitored the growth of *A. rectalis* in YBHIc without L-cysteine primary supplementation in the presence of varying concentrations of L-cysteine or L-methionine (**Fig. S1B**). While no growth was observed in the absence of either amino acid, supplementation with L-cysteine restored growth confirming that L-cysteine supplementation is essential for *A. rectalis* growth. In contrast, L-methionine failed to restore growth. Supplementation of NaHS in YBHIc without L-cysteine primary supplementation restored the growth of *A. rectalis* (**Fig. S1C**). These findings suggest that H₂S is used by *A. rectalis* for *de novo* synthesis of L-cysteine, explaining at least in part its effects on *A. rectalis* growth.

### Sulfur metabolism is dysregulated in the microbiota of IBD patients

To assess the human relevance of our findings, we analyzed the correlation between *F. nucleatum* and *A. rectalis* using the metagenomics dataset from the Suivithèque cohort. We found that *F. nucleatum* abundance was inversely correlated with *A. rectalis* abundance (**Fig. S2A**). Indeed, *A. rectalis* was prevalent in healthy controls, in whom *F. nucleatum* was essentially undetectable, whereas in IBD patients the presence of *F. nucleatum* was associated with a marked decrease in *A. rectalis* abundance. This inverse relationship was further confirmed using presence/absence data: within the IBD cohort, detection of *A. rectalis* was significantly less frequent in samples where *F. nucleatum* was present (Fisher’s exact test, OR=0.27, 95% CI [0.13–0.52], p=3.2×10⁻⁵) (**Fig. S2B**).

These results indicate that IBD patients experience an increase in the H_2_S-producing bacterium *F. nucleatum* concomitantly with a loss of the H_2_S-consumer *A. rectalis*. This observation is consistent with previous studies that have reported higher H₂S levels in the feces of IBD patients than in healthy controls, in line with an increased abundance and activity of sulfate-reducing bacteria in this population,^53,54^ and with the finding that H_2_S is among the metabolites with significantly reduced metabolite exchange score in IBD microbiomes when compared to the healthy subjects, suggesting significant loss of microbial cross-feeding partners.^55^ Consistently, we found that genes encoding sulfur metabolism (both synthesis and consumption) were significantly enriched in the fecal metagenome of IBD patients compared to healthy controls (**Fig. S2C**). Together, these results revealed dysregulated sulfur metabolism in the microbiota of IBD patients, consistent with previous literature.

### *A. rectalis* detoxifies *F. nucleatum*-derived H₂S, restoring epithelial respiration and reducing disease severity in mice

Excessive H_2_S produced by bacteria, such as *Desulfovibrio* and *Fusobacterium*, has been linked to mitochondria dysfunction in epithelial cells during inflammation.^56,57^ Hence, we first examined the impact of NaHS (H_2_S donor) on real-time bioenergetic profile in human epithelial NCM460 cells using Seahorse metabolic flux technology. Basal stimulation with NaHS induced a dose-dependent decrease of oxidative phosphorylation (OXPHOS) assessed through the oxygen consumption rate (OCR) measurement (**Fig. 4A, B**). NaHS modulated OCR levels in response to oligomycin, FCCP, and Rot/AA, showing inhibitory effects on OXPHOS parameters, including basal respiration, ATP production and maximal respiration of NCM460 cells. It indicates that high concentrations of H_2_S can be detrimental to mitochondrial respiration in intestinal epithelial cells. To further investigate whether energy metabolism in epithelial cells could be modulated by the cross-feeding of H_2_S between *F. nucleatum* and *A. rectalis,* we studied real-time bioenergetic profiles in NCM460 cells stimulated with SNs from monoculture and coculture of *F. nucleatum* and *A. rectalis*. *F. nucleatum* supernatant inhibited OCR in NCM460 cells **(Fig. 4C, D)**, in a manner similar to NaHS. Interestingly, supernatant of *F. nucleatum* cocultured with *A. rectalis* alleviated the inhibition observed with *F. nucleatum* supernatant on basal respiration, maximal respiration and ATP production coupled with respiration **(Fig. 4D)**. Since *A. rectalis* is known to produce butyrate,^58^ which improves OXPHOS^59^, we also evaluated whether the effect of the co-culture supernatant on cells could be attributed to butyrate. To do this, we added butyrate and *F. nucleatum* supernatant on NCM460 and observed that the addition of 1 mM or 10 mM butyrate did not prevent the respiratory inhibition induced by *F. nucleatum* supernatant (**Fig. S3A, B**), indicating that the effect of the co-culture supernatant on cells is independent of butyrate production by *A. rectalis*. To further substantiate the link between H₂S present in bacterial supernatants and the inhibition of mitochondrial respiration, we stimulated the NCM460 cells with reconstituted *F. nucleatum* supernatant after lyophilization and showed that lyophilization of the *F. nucleatum* supernatant, resulting in H₂S depletion (**Fig. 3B**), attenuated its inhibitory effect on mitochondrial respiration in NCM460 cells (**Fig. 4E, F**). In addition, supplementation of the co-culture supernatant with increasing concentrations of H₂S resulted in a dose-dependent inhibition of mitochondrial respiration in NCM460 cells (**Fig. 4G, H**). All the above data indicated that H_2_S produced by *F. nucleatum* contributes substantially to mitochondrial respiration inhibition in intestinal epithelial cells, and that its consumption by *A. rectalis* relieves this inhibition.

**Fig. 4.**
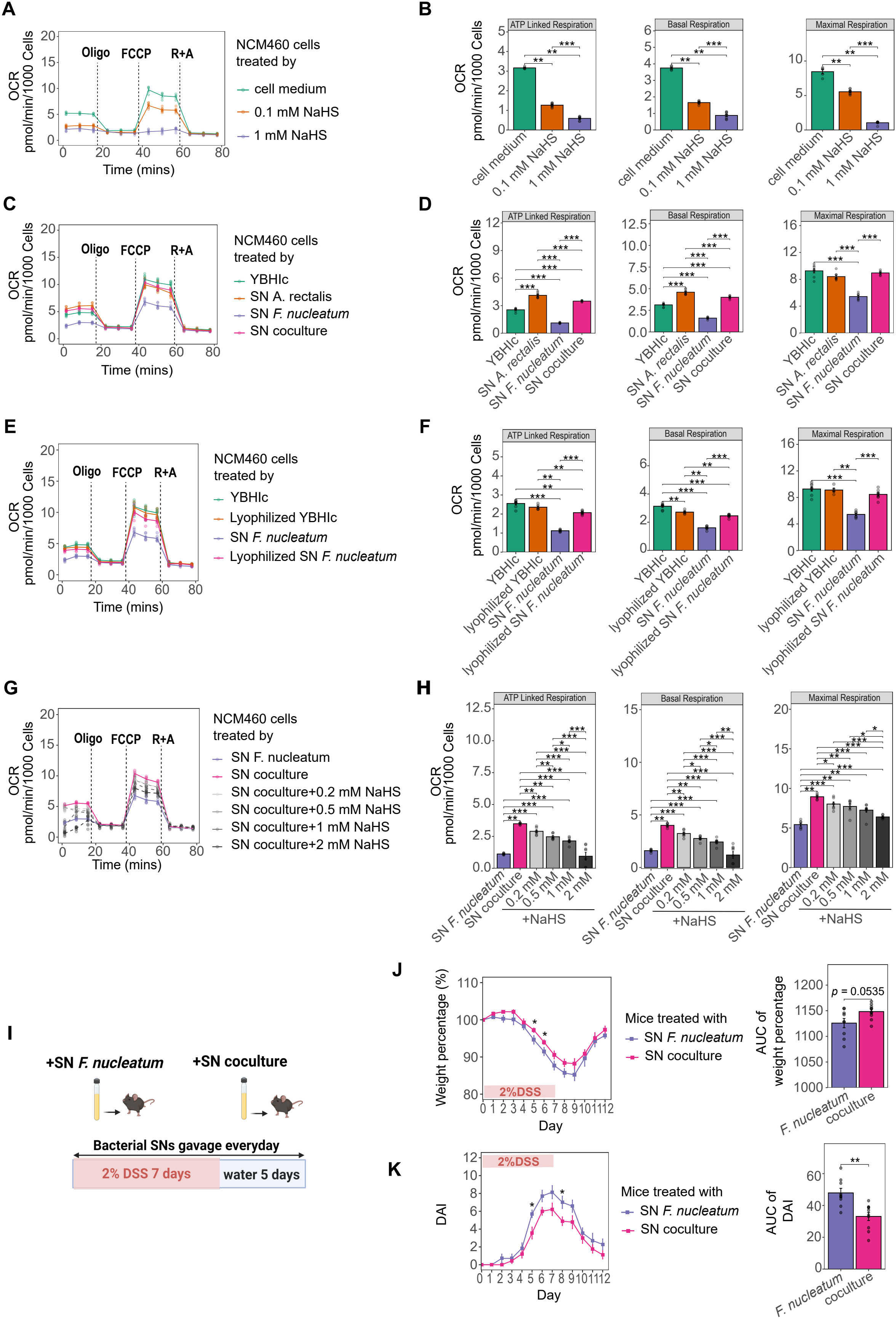
*A. rectalis* detoxifies *F. nucleatum*-derived H₂S, restoring epithelial respiration and reducing disease severity in mice. **(A)** Mito stress oxygen consumption rate curve; **(B)** ATP linked respiration, basal respiration, and maximal respiration in Mito stress assay of NCM460 cells stimulated with 0.1 mM or 1 mM NaHS, n=5-8. **(C)** Mito stress oxygen consumption rate curve; **(D)** ATP linked respiration, basal respiration, and maximal respiration in Mito stress assay of NCM460 cells stimulated with supernatants from monoculture or coculture of *F. nucleatum* and *A. rectalis*, n=6-8. **(E)** Mito stress oxygen consumption rate curve; **(F)** ATP linked respiration, basal respiration, and maximal respiration in Mito stress assay of NCM460 cells stimulated with untreated or lyophilized supernatants of *F. nucleatum*, n=5-8. **(G)** Mito stress oxygen consumption rate curve; **(H)** ATP linked respiration, basal respiration, and maximal respiration in Mito stress assay of NCM460 cells stimulated with coculture supernatants supplemented with 0.2 to 2 mM NaHS, n=6-8. **(I)** Schematic diagram showing the protocol of *in vivo* work. Body weight curve **(J)** and DAI scoring **(K)** of mice along the experiment, n=9 for *F. nucleatum* supernatant group and n=10 for coculture supernatant group. Bars in the graphics represent mean ± sem and individual point denotes biological replicate. Data were analyzed using Wilcoxon test (B, D, F, H, J, K). \**p* <= 0.05, \*\**p* <= 0.01, \*\*\**p* <= 0.001. Oligo: oligomycin, FCCP: Trifluoromethoxy carbonylcyanide phenylhydrazone, R+A: rotenone and antimycin A.

To validate our findings and further assess their relevance in an *in vivo* inflammatory context, we used a murine model of dextran sulfate sodium (DSS)-induced colitis. Mice were daily gavaged for the course of the experiment with supernatants of *F. nucleatum* alone or cocultured with *A. rectalis* (**Fig. 4I**). Compared to *F. nucleatum* supernatant alone, coculture supernatant decreased weight loss (**Fig. 4J**) and Disease Activity Index (DAI, **Fig. 4K**), indicating an alleviation of symptoms and lower inflammation. These results indicate that *A. rectalis* consumed H_2_S produced by *F. nucleatum,* thus alleviating its harmful effects on intestinal inflammation.

## Discussion

The gut microbiota of patients with IBD is characterized by an enrichment of pro-inflammatory bacterial species and a reduction in anti-inflammatory bacterial species.^4^ Recent metagenomic analyses of stool samples from IBD patients and healthy controls revealed that disease-associated species outcompeted their healthy counterparts during inflammation.^60^ Here, our screen showed that the growth of IBD-depleted species can be differentially affected by the supernatants from IBD-enriched species, highlighting the differential role of small molecules secreted by bacteria in microbial interactions. In this study, we focused on the interplay between *F. nucleatum* and *A. rectalis*.

*F. nucleatum* is an oral bacterium known to colonize colorectal tumors, where it is thought to play an important role in cancer progression.^61^ In addition, its levels are increased in IBD patients^28^ and recent work suggested that it promotes the development of UC by inducing the autophagic cell death of intestinal epithelium.^62^ On the other hand, *A. rectalis,* formerly known as *Eubacterium rectale*, acts as an important butyrate producing bacterium in human intestine^63,64^ and its levels are decreased in IBD patients.^34,65^ Little was known until now about the interaction between *F. nucleatum* and *A. rectalis*, apart from an early study suggesting coaggregation between the two bacteria.^66^ In addition, a recent study proposed that *A. rectalis* contributed to tumor initiation acting as “driver” bacterium and decreased gradually owing to the high competition from the “passenger” bacterium, like *F. nucleatum*, in tumor niche.^67^ Here, we discovered that *F. nucleatum* supernatant promotes *A. rectalis* growth and our aim was to unravel the molecular mechanism underlying this interaction. It was known in the literature that *F. nucleatum* produces pyruvate, NH_3_ and H_2_S from L-cysteine.^50^ Surprisingly, we found that *F. nucleatum* consumed pyruvate in the different media we used, ruling out its role in the cross-feeding between *F. nucleatum* and *A. rectalis.* Alternatively, our results highlighted that H_2_S produced by the metabolism of L-cysteine in *F. nucleatum* promoted the growth of *A. rectalis*. The use of *F. nucleatum* mutants deficient in H₂S biosynthesis in future studies would provide further mechanistic insight into the role of H₂S in the interaction between *F. nucleatum* and *A. rectalis.* Interestingly, *A. rectalis* can catabolize sulfoquinovose into 2,3-dihydroxypropane-1-sulfonate, thereby promoting H_2_S production in *Bilophila wadsworthia*.^68^ Although elucidating the mechanism of detection and action of H_2_S by *A. rectalis* is beyond the scope of this study, *in silico* reconstruction of sulfur metabolism pathways in *A. rectalis* as well as experimental work suggest that *A. rectalis* uses exogenous H_2_S for *de novo* synthesis of L-cysteine, which is essential for the growth of *A. rectalis*. Other mechanisms are not to be excluded, as some studies have shown that H_2_S can modify the physiology of bacteria through several mechanisms. As a common sulfur source in intestine, H_2_S is involved in the metabolism of sulfate assimilation and dissimilation and therefore the growth of gut microbes.^69–71^ H_2_S can be beneficial for bacteria subjected to oxidative stress caused by antibiotics, but becomes toxic in case of overdose.^72,73^ High resolution respirometry, transcriptomics and mass spectrometry established that H_2_S stimulates bacterial respiration and bioenergetics predominantly *via* cytochrome bd oxidase and reverses •NO-mediated inhibition of respiration in *Mycobacterium tuberculosis*.^74^ In addition, H_2_S can be utilized as electron donor to provide extra energy in some purple photosynthetic bacteria, like *Rhodobacter capsulatus*.^75^ Enzymes expressed in bacteria, such as sulfide:quinone reductases (SQRs) and flavocyt c sulfide dehydrogenases (FCSDs), are responsible for oxidation of H_2_S at the first step of electron transport chain in anaerobic respiration.^76^

While a potential detrimental role of H_2_S has been linked to IBD,^77,78^ much less is known about gut microbiota contributions towards sulfur metabolism and its role in intestinal inflammation. Metwaly and colleagues showed disease-associated enrichment of sulfate-reducing bacteria in CD patients with active disease.^79^ In addition, recent work identifies a lack of bacteria with the ability to consume hydrogen sulfide as the main distinguishing microbiome feature of CD.^55^ We further confirmed these findings by analyzing metagenomic data from the Suivithèque cohort and showing enrichment of sulfur metabolism genes in IBD patients.

All this evidence suggests that microbial cross-feeding plays a significant role in the metabolic dysfunction associated with IBD. An overproduction of H_2_S caused by sulfide producing bacteria is correlated with the aggravation of inflammation in IBD patients with decreased capacity of sulfide detoxification.^57,80^ Disturbed metabolic circuits are involved in mitochondrial perturbations in epithelial cells, which contribute to IBD pathogenesis.^56^ In our study, the decrease of H_2_S by *A. rectalis* in the supernatants of *F. nucleatum* and of *in vitro* culture of human gut microbiota highlight a regulatory role of *A. rectalis* in the maintenance of sulfide balance in microbial community. *A. rectalis* consumed *F. nucleatum*-derived H₂S and thereby mitigated its inhibitory effect on mitochondrial respiration in NCM460 intestinal epithelial cells. In mice with DSS-induced colitis, supernatant of *F. nucleatum* cocultured with *A. rectalis* lessened weight loss and disease activity compared to *F. nucleatum* alone. Hence, our findings provide evidence that the metabolic interplay arising at microbial levels ultimately affects bioenergetics of intestinal epithelium and severity of intestinal inflammation in host. This study reveals a metabolic bridge between two IBD-associated microbes. H_2_S mediates the interaction between *F. nucleatum* and *A. rectalis*, and shapes both energy metabolism of intestinal epithelium and disease severity in murine colitis, underscoring the importance of microbial interactions in host health. Strategies targeting microbial interactions should be considered in the future design of treatments for IBD.

## Author contributions

Y.H. and N.R. conceived and designed the study and performed the data analysis. Y.H. performed the experiments with input from C.A., L.B., R.O.F., V.P.P., Q.L. and N.R. Y.H., C.A. and P.G.V. performed the bioinformatics analysis. Y.H., H.S. and N.R. wrote the manuscript with input from all co-authors. All authors read and approved the final manuscript.

## Acknowledgements

We thank the volunteers recruited in this project and all colleagues from Sokol-Rolhion team for insightful discussion. We would like to thank the animal facility care staff of the Saint-Antoine Hospital (UMRS_938, PHEA) for their technical support, Véronique Robert (INRAE, France) for providing bacterial strain, and Isabelle Martin-Verstraete (Institut Pasteur, France) for helpful discussion.

## Ethics approval and consent to participate

All research studies on humans have been performed in accordance with the principles stated in the Declaration of Helsinki. The protocols of human stool collection were approved by the local ethics committee (Comité de Protection de Personnes Ile de France IV, IRB00003835 Suivitheque study; registration no. 2012/05NICB). All human samples were collected with informed written consent. For mice experiments, the study was carried out in strict accordance with the recommendations in the Guide for the Care and Use of Laboratory Animals of the French Ministry of Agriculture, the European Union and ARRIVE guidelines. All animal experiments were approved by the Institutional Ethics Committee and the French Ministry of Research (#56677-2025090108384051_v1). All efforts were made to minimize animal suffering.

## Data availability statement

Shotgun metagenomics data have been deposited on the ENA archive (https://www.ebi.ac.uk/ena/browser/view/PRJEB114255, accession number PRJEB114255) and are publicly available as of the date of publication. Any other data that support the findings of this study are available from the corresponding author upon request.

## Declaration of Generative AI Use

During the preparation of this work, the authors used ChatGPT (OpenAI) and Claude to assist with language editing, text refinement, and improvement of manuscript readability. The authors critically reviewed and revised all generated content and take full responsibility for the final content of the manuscript.

## Additional information

## Supplementary Materials and Methods

**Fig. S1.**
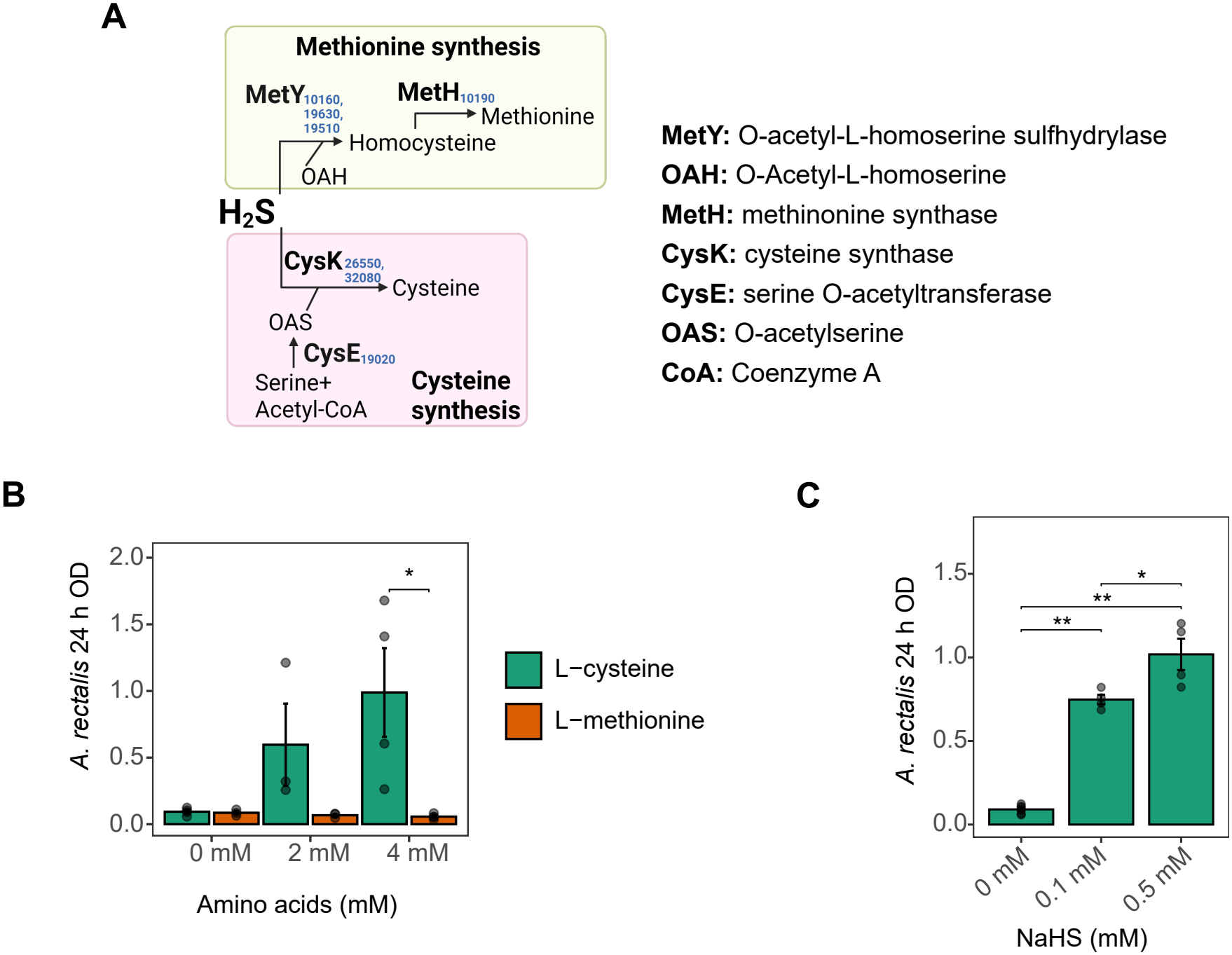
H_2_S contributes to the synthesis of endogenous L-cysteine and supports the growth of *A. rectalis*. (**A**) Predicted sulfide assimilation pathways in *A. rectalis*. (**B**) OD_600_ of *A. rectalis* grown for 24 h in L-cysteine-free YBHIc supplemented with different concentrations of L-cysteine or L-methionine, n=3-4. (**C**) OD_600_ of *A. rectalis* grown for 24 h in L-cysteine-free YBHIc supplemented with different concentrations of NaHS, n=4. Bars in the graphic represent mean ± sem and individual point denotes biological replicate. Data were analyzed using Wilcoxon test in (B, C). \**p* <= 0.05, \*\**p* <= 0.01.

**Fig. S2.**
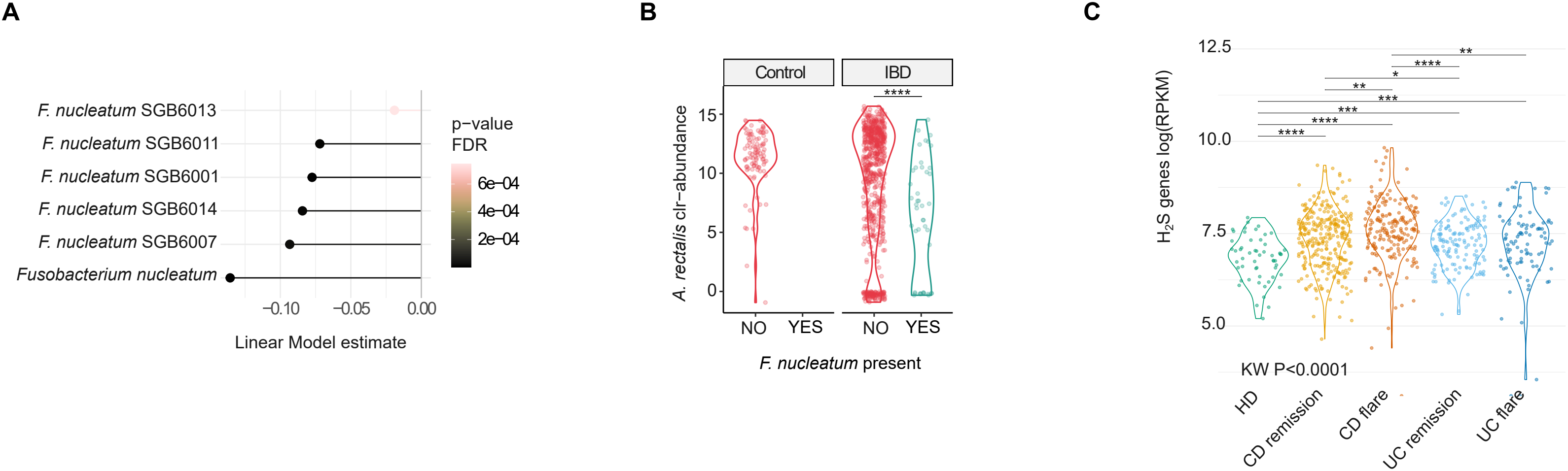
*F. nucleatum* is inversely associated with *A. rectalis* abundance and sulfur-metabolism gene abundance is elevated in patients with IBD. (**A**) Multivariable linear model estimates for the association between *F. nucleatum* (species-level and individual SGBs) and *A. rectalis* CLR-abundance, adjusted for disease state, antibiotic use, age, sex, and BMI. (**B**) *A. rectalis* CLR-abundance stratified by *F. nucleatum* presence/absence, in controls (Healthy Donors) and IBD patients (Wilcoxon test ****p < 0.0001). (**C**) H₂S-metabolism gene abundance (log RPKM) across healthy donors (HD) and IBD subgroups (CD/UC, remission/flare) (Kruskal-Wallis p < 0.0001; pairwise Wilcoxon comparisons shown, \**p* < 0.05, \*\**p* < 0.01, \*\*\**p* < 0.001, \*\*\*\**p* < 0.0001).

**Fig. S3.**
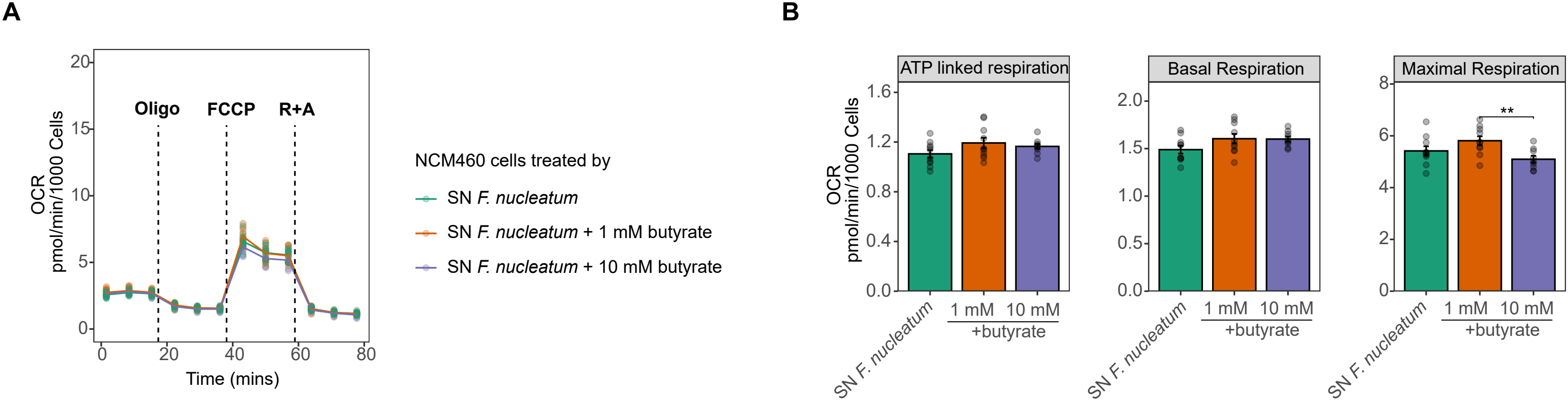
Butyrate did not restore the mitochondrial respiration inhibited by *F. nucleatum* supernatant in NCM460 cells. **(A)** Mito stress oxygen consumption rate curve; **(B)** ATP linked respiration, basal respiration, and maximal respiration in Mito stress assay of NCM460 cells stimulated with *F. nucleatum* supernatant alongside 1mM or 10mM butyrate, n=9-10. Bars in the graphic represent mean ± sem and individual point denotes biological replicate. Data were analyzed using Wilcoxon test in (B). \*\**p* <= 0.01. Oligo: oligomycin, FCCP: Trifluoromethoxy carbonylcyanide phenylhydrazone, R+A: rotenone and antimycin A

